# Microcontroller-based Transcutaneous Amphibian Stimulator (miTAS) for Collecting Skin Secretions from Small Amphibians

**DOI:** 10.64898/2026.12.23.776413

**Authors:** Stephen G. Lubchenko, Galina V. Aglyamova, Tyler Adams, Mara C. Sidloski, Ralph A. Saporito, Adam M. Stuckert

**Affiliations:** Bellaire High School, Bellaire, TX 77401; Department of Biology and Biochemistry, University of Houston, Houston, TX 77004; Department of Biology, John Carroll University, University Heights, OH 44118

**Keywords:** skin secretions, amphibians, electrostimulation, DIY programmable device

## Abstract

Amphibian skin possesses a suite of chemical compounds which play important roles in protecting animals from the environment, including antipredator toxins, antimicrobial peptides, and thermoprotective secretions. Such chemicals are increasingly the focus of ecologists, evolutionary biologists, and bioprospectors, but collecting these has historically required lethal sampling. Here, we present a novel, simple, non-lethal electric stimulation device for collecting skin secretions from small amphibians. This device can be built without prior experience in electronic or software engineering. The design of the device, which we call Microcontroller-based Transcutaneous Amphibian Stimulator (miTAS), takes advantage of cheap, commercially available microcontrollers which can be easily programmed. We provide detailed, step-by-step instructions on how to assemble and program the device. To validate the efficiency of miTAS, we conducted a short-term feeding experiment using the toxin-sequestering poison frog *Ranitomeya imitator.* We demonstrate that our miTAS device elicits the secretion of toxins, thereby indicating that it can be used for non-lethal studies of amphibian skin compounds.

## Introduction

Skin is the largest organ in the majority of vertebrate animals. While skin has many functions, the most important one is that it separates and protects the body from the environment, including temperature, solar radiation, diseases, and predators (Akat et al., 2022). Chemical compounds in the skin are commonly used for signaling and defense throughout the animal kingdom (Brückner & Parker, 2020; Quagliata et al., 2006). Among amphibians, these compounds are typically stored in specialized glands and released (or secreted) onto the skin by contractions of the surrounding muscle-like myoepithelial cells (Wanninger et al., 2018). The content of skin glands can include, but is not limited to, mucus, pheromones, antimicrobial peptides, and defensive chemicals. Compounds from secretions have been investigated in diverse areas of natural science for more than half a century (Clarke, 1997; Daly, 1998; Daly et al., 1965; Demori et al., 2019), and have enriched our understanding of the innate immunity via skin antimicrobial peptides (Rollins-Smith, 2023; Varga et al., 2019; Zasloff, 1987), clarified the mechanisms of ion channel activation and neuromuscular transmission (Daly, 1998; Kouvatsos et al., 2016; Morales-Perez et al., 2016; Senanayake & Roman, 1992), illustrated chemical communication through pheromones (Sakurai, 2014; Sakurai et al., 2004; Woodley & Staub, 2021), and aided in the search of new potent, non-opioid analgesics (Daly et al., 2000a; Traynor, 1998).

One well characterized group of organisms with a wide variety of skin secretions are the Neotropical poison frogs of the family Dendrobatidae. These small amphibians evolved to acquire multiple dietary toxins, mostly lipophilic alkaloids, from their arthropod prey and sequester these compounds into the specialized skin serous glands for their own protection (Daly et al., 2000b; Saporito et al., 2007a, 2009). More than 600 alkaloids have been identified in skin secretions from Dendrobatidae (Daly, 1998; Daly et al., 1994, 2005; Darst et al., 2005; Saporito et al., 2012), and a single frog can possess multiple alkaloid classes, with high variability between individuals, populations, and species (Saporito et al., 2007b, 2010, 2012; Savitzky et al., 2012). As skin-alkaloid profiles are thought to reflect long-term xenobiotic intake, poison frogs provide an attractive system for linking environmental chemistry to organismal physiology.

Traditionally, collecting chemical compounds such as toxins from a frog required the sacrifice of an animal to extract the chemicals from their skin. Globally, amphibian populations have been negatively impacted by natural and anthropogenic factors, such as epidemic diseases, climate change, and habitat loss (Hof et al., 2011). As a result, it is estimated that approximately 40% of amphibian species are globally threatened (Luedtke et al., 2023). Therefore, methods that decrease the effect on natural populations are critically important. Additionally, non-lethal methods allow the measurement of skin compounds content several times in the same animal, thereby enabling longitudinal studies.

Among the non-lethal methods to collect amphibian skin compounds, the application of small electrical current stands out in terms of ease, reliability, and relatively low harm to the animal (Chen et al., 2003; Tyler et al., 1992; Grant and Land, 2002). Grant and Land (Grant and Land, 2002) designed an electrical Transcutaneous Amphibian Stimulator (TAS) capable of generating a rectangular-wave shaped electrical signal whose peak voltage can be varied between 0 and 18 volts. The upper limit is high enough to induce secretion even in large amphibians. Such devices have been successfully employed in wild collection and experimental studies (Basham et al., 2021; Bolton et al., 2017; Hantak et al., 2013; Porras-Brenes et al., 2025; Schulte et al., 2017; Tartara et al., 2026). The use of the method has been however limited by a lack of commercially available TAS-devices that are suitable for field and laboratory-based studies. Further, the electronic circuit of the TAS-device consists of dozens of conventional electronic components, such as transistors, capacitors, etc. and requires considerable skill to assemble. Overall, understanding or modifying the circuit design requires an understanding of basic electrical engineering that is above and beyond that of most biologists. As a result, there is a clear need for the development of cheap, easy-to-create tools to electrically stimulate the excretion of skin compounds.

We present here a new, simpler approach to building TAS-devices that takes advantage of recent advances in consumer electronics, while adhering to the philosophy behind the method proposed by Grand and Land (Grant and Land, 2002). Low-cost programmable electronic chips, called “microcontrollers,” have become widely available and can be readily programmed to generate signals of various shapes. Although the output of such microcontrollers is relatively low-voltage (≤ 3.3 V), it is sufficient to electro-stimulate smaller amphibians. Because of the ubiquity of such microcontrollers in a wide variety of applications, easy-to-install drivers are available for common operating systems, thus requiring only basic programming skills to program the device.

At the same time, because our device essentially consists of two components, the assembly can be done by a non-expert, potentially without soldering components. An added benefit of our device is that a variety of signal shapes can be easily programmed without having to re-design the circuit. In our Microcontroller-based TAS (miTAS) device we have employed a rectangular wave (**Fig. 1**). The signal is periodic with period *t*. Each period contains a rectangular pulse of duration *t*_1_ followed by a pause of duration *t*_0_. The duty cycle, by definition, is equal to the ratio *t*_1_/*t*.

**Figure 1:**
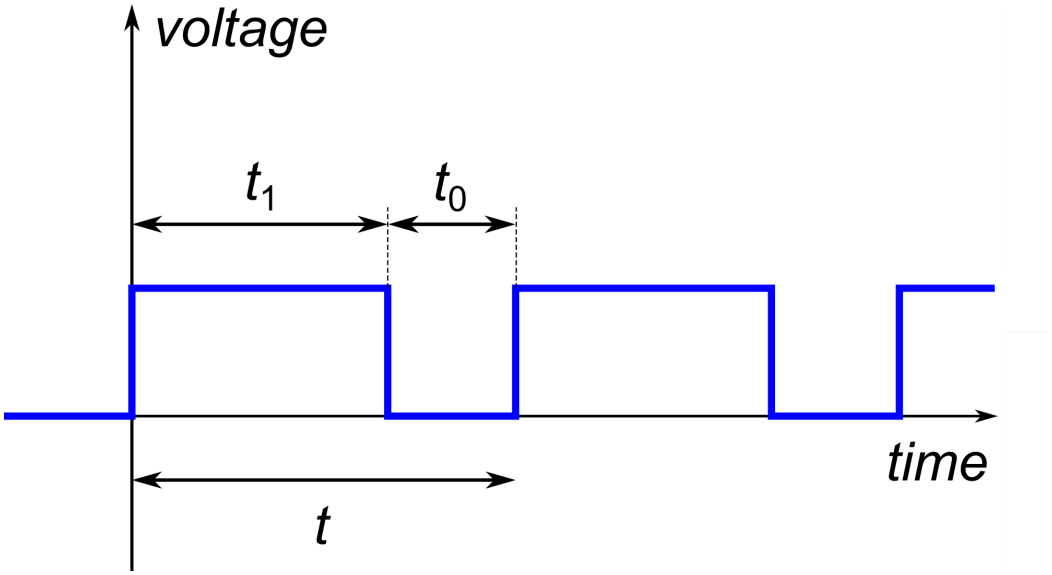
The time profile of the rectangular wave signal and the graphical definition of its parameters.

Here, we provide step-by-step instructions on how to assemble and program miTAS. Additionally, we describe an experiment in which we tested the efficacy of the miTAS device for the collection of skin secretions in an alkaloid-feeding experiment with captive-bred poison frogs (*Ranitomeya imitator*). While these frogs possess alkaloids in the wild, they do not produce these alkaloids *de novo*, and therefore captive-bred animals are alkaloid-free. We fed frogs a small amount of the alkaloid decahydroquinoline (DHQ) and verified the secretion of alkaloids when stimulated by miTAS.

## Methods

Here, we provide a basic overview on how to assemble the hardware and code the microcontroller in C++, along with a brief description of the device’s components. More detailed, step-by-step instructions as well as a list of electrical components are available in the **Supplemental Materials** as well as online at https://github.com/AdamStuckert/miTAS. The miTAS is most stable and suitable for field experiments when soldered. However, for those with limited experience in putting together circuits, it is possible to construct a prototype device using a breadboard to first test the parts without making permanent connections (Supplemental Materials), although it will be less stable to physical jostling.

### Assembly and basic description of the components

The circuit diagram of the device is schematically shown in **Fig. 2**. The device’s main component is the ESP32 microcontroller **(Fig. 3a)**, although other microcontrollers can be substituted. Microcontrollers are ready-made, low-cost programmable computer units that can be used to control interactions among several input and output peripherals. In our case, the microcontroller is programmed to produce a rectangular-wave signal whose parameters are governed by four buttons, shown as switches on the diagram **(Fig. 2)**, and monitored using the OLED screen display **(Fig. 3b)**.

**Figure 2:**
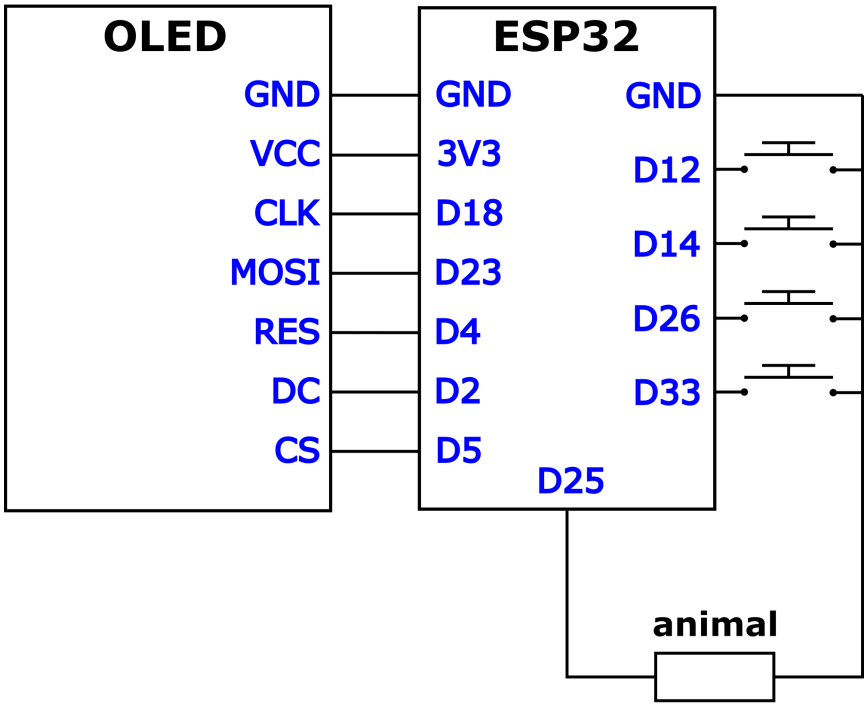
Diagram of the electronic circuit; ‘ESP32’ is the microcontroller, ‘OLED’ is the monitor, the resistor labelled ‘animal’ represents the amphibian. Only the labels of the pins we used to build this device, see Figs. 3a and 3b, are shown. The four switches shown on the right represent the buttons.

**Figure 3:**
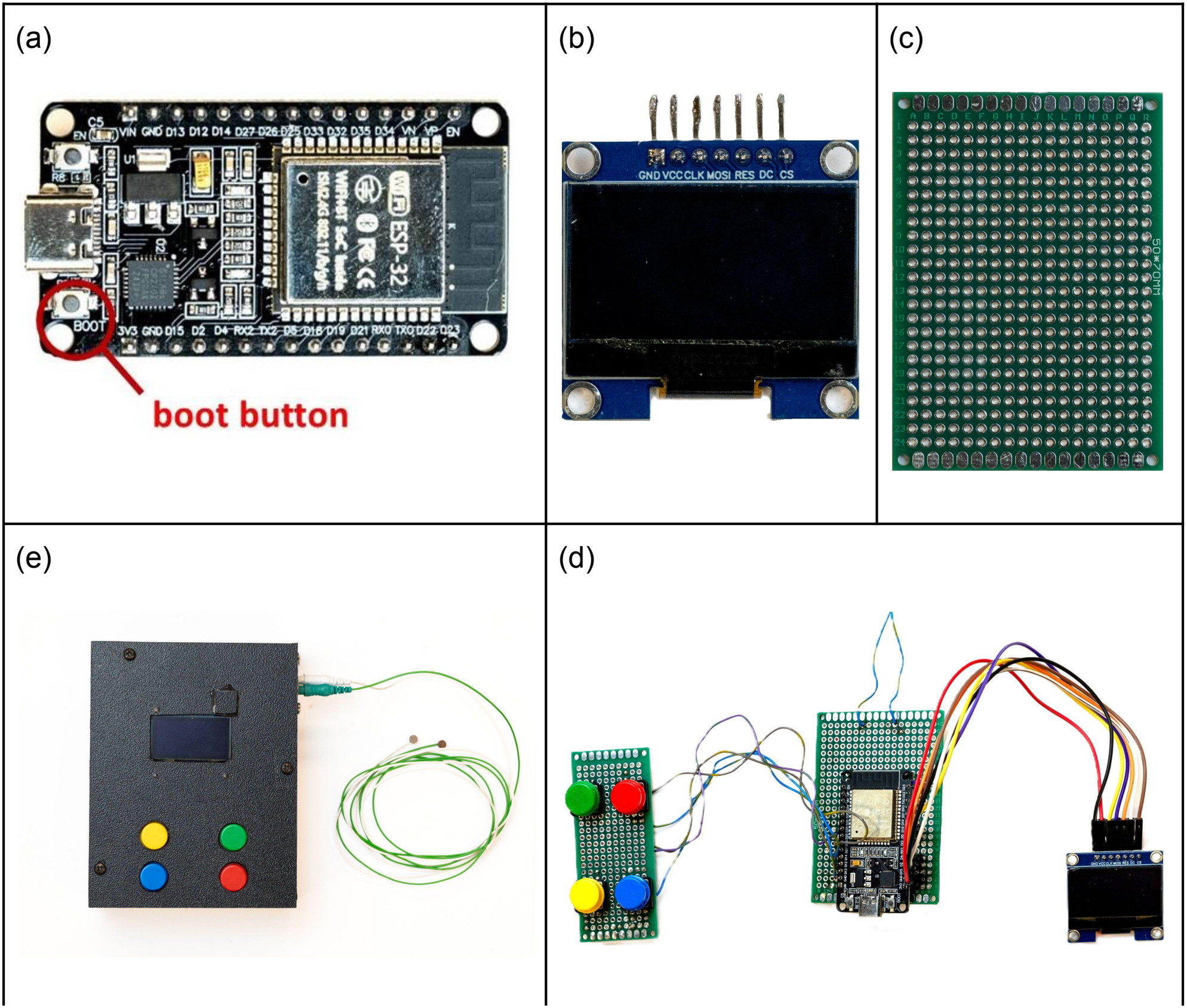
(a) The microcontroller, (b) the digital display, (c) the protoboard. (d) Major elements connected via soldering. (e) The assembled miTAS device.

The microcontroller (**Fig. 3a**) is a single unit, consisting of several parts permanently soldered on a small circuit board. It has a USB-C port that allows for easy connection to a computer by way of a USB-C cable during the programming stage. The device receives all of the necessary power from the computer through the same USB-C port. After programming, power can be supplied by a standard USB-C plug-in charger, mobile power bank, or a laptop. This flexibility allows the device to be used in the field.

The display (**Fig. 3b**) is a low-cost 64×128 rectangular array of monochrome pixels, which allows the viewing of a modest number of readings. The signal itself is applied to the animal through special-purpose electrodes (4 mm Ag/AgCl Sintered Electrodes, Extra Flat; Neurospec AG; NS7632-4W).

The pins on the circuit board housing the microcontroller will be soldered to a standard 50 x 70 mm protoboard (**Fig. 3c**). Thirteen of the pins are connected to the display, the buttons, and the electrodes via soldering (**Fig. 3d**); the labels of these pins as indicated in **Fig. 2**.

The display and buttons are mounted on the top panel of the device’s box, the protoboard is mounted inside the box, and electrode sockets are mounted on a side panel of the box **(Fig. 3e)**. The box itself can be 3D printed with the provided STL and 3MD files found in the linked GitHub repository, or made by cutting up commercially available acrylonitrile butadiene styrene (ABS) plastic sheets and gluing them together using ABS cement.

### Programming the device

After the device, permanent or prototype, is assembled, it can be connected to a personal computer via the USB-C port on the ESP32 microcontroller with a USB cable. Communication and programming the microcontroller can be done with the help of software called Arduino IDE, which has a GUI allowing the user to read and edit the program. Two subsections in the **Supplemental materials** provide step-by-step instructions on how to install the software and upload the custom code respectively.

The monitor can be programmed to show a variety of text. For this device, we have chosen to display the following parameters on the monitor: (1) the peak voltage, (2) the repeat frequency, 1/*t*, of the signal, (3) the pulse width (default: 4ms), (4) duty cycle *t*_1_/*t*, (5) the average voltage.

### Experimental validation of miTAS function

To confirm the effectiveness of the miTAS we tested if electrostimulation yields quantifiable amounts of alkaloid in the skin secretions of small poison frogs. For this, we used five colony-born *Ranitomeya imitator* adult frogs (hybrids from the Sauce and Baja Huallaga populations, Understory Enterprises) which were never exposed to alkaloids before. As poison frogs acquire skin alkaloids from their diet (Saporito et al., 2004, 2007a, 2012), colony-born frogs are alkaloid-naive. Alkaloids can be orally administered to frogs to study their effects on frog physiology and gene expression, and these studies have resulted in alkaloid accumulation in skin and other organs (Alvarez-Buylla et al., 2022; Jeckel et al., 2026a, 2026b; Waters et al., 2024). In our experiment, we fed frogs the synthetic alkaloid decahydroquinoline (mixture of *cis*- and *trans*-DHQ; Sigma, Santa Cruz Biotechnology, SC-227742) orally, three times a week, for 2.5 weeks. The single administered dose was 5 µl of 4 µg/µl DHQ in saline solution (0.9% sodium chloride in water) per frog, for a weekly dose of 60 µg. In total, each experimental frog received 140 µg of DHQ. Five control *R. imitator* adult frogs did not receive the DHQ treatment and were used as a control.

During the experiment, frogs were housed in groups of 2 or 3 frogs in plastic boxes (28.5 x 19.5 x 17 cm) with holes for ventilation. They were provided with digging substrate (sphagnum moss), shelter (a coconut hut), and water (breeding pools made from 50 ml conical tubes with 10-15 ml of purified water). Frogs were fed *Drosophila melanogaster* dusted with calcium four times a week and regularly misted with water.

After concluding the feeding trials, we used our newly built miTAS device to deliver a small electric current to the animal skin. All ten frogs, five control and five DHQ-fed, were electrostimulated with the miTAS device. The electrostimulation (Max. voltage 3.3V; Avg. 2.5V; 130 Hz, Pulse width 4; Duty cycle 76%) was applied in 3 sessions of 30 seconds each, with one-directional strokes/massage of the dorsal skin by two electrodes moving from the back toward the head of the animal **(Fig. 4a)**. Skin secretions were collected between sessions, with small (1.5 x 1.5 cm) pieces of Kimwipe tissue using thick-tip curved forceps (new tissue piece after each session; 3 pieces per frog), that were then placed into 2 ml of 100% methanol in 4 ml glass vials with PTFE-lined caps (hereafter referred to as the methanol extract). After each 30-seconds long session of secretion collection, frogs were sprayed with clean water to keep their skin moist and resistance low. We collected five methanol extract samples from DHQ-fed frogs, five methanol extracted samples from control frogs, one tube per frog, and one additional control sample of Kimwipe tissue pieces only. All samples were stored at minus 20°C and later analyzed by gas chromatography/mass spectrometry (GC/MS) for DHQ content.

**Figure 4:**
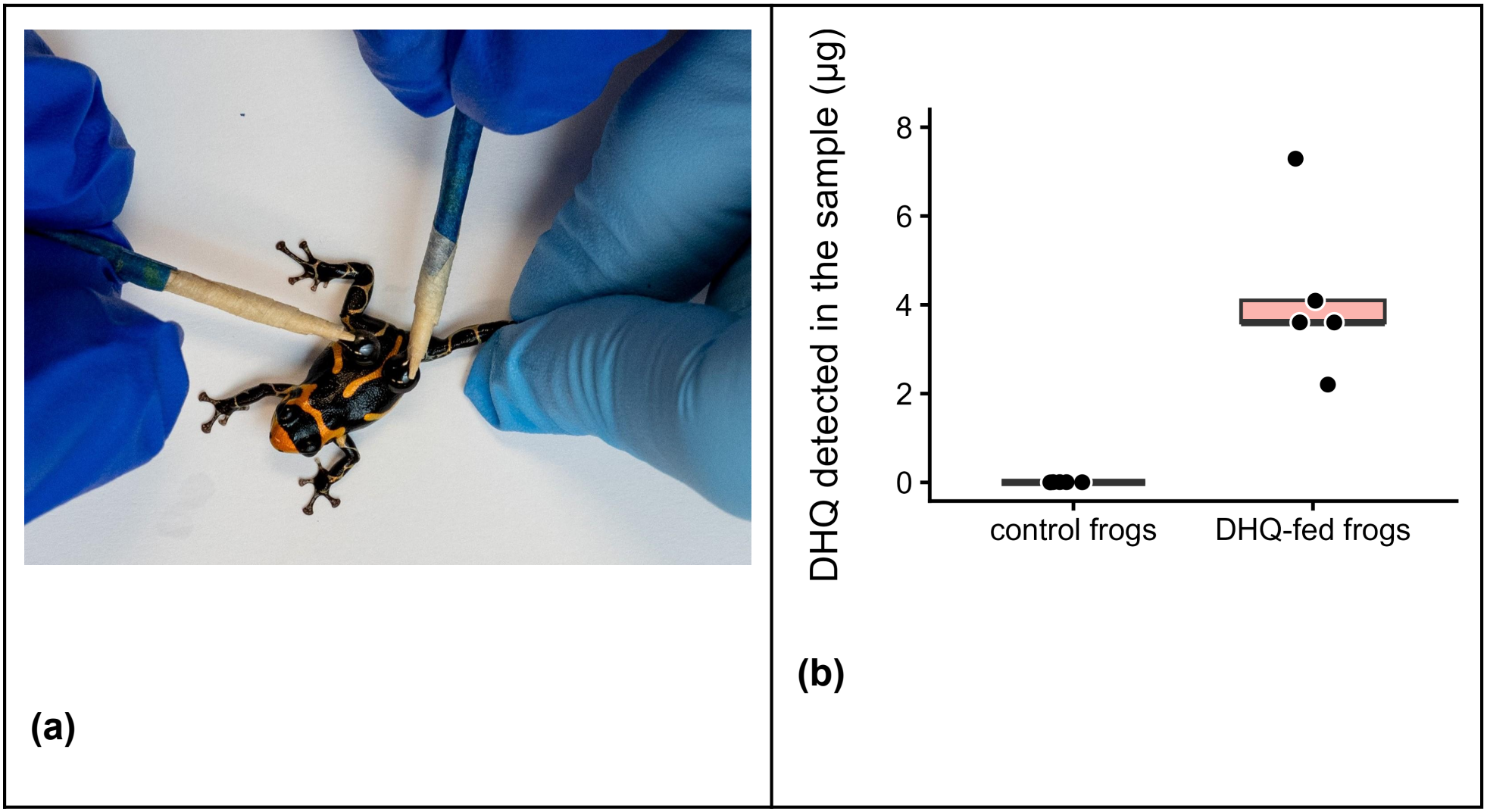
(a) Electrostimulation of a frog with a pair of electrodes. (b) DHQ content in the collected secretions of control and DHQ-fed frogs.

After the end of the experiment frogs were returned to their permanent glass terrariums. None of the frogs displayed signs of adverse effects from the procedure (i.e., animals were active and started to move immediately when released). All animal procedures were approved by UH IACUC 202200038.

### Gas chromatography/mass spectrometry (GC/MS) analysis

#### Sample preparation

For each sample, the 2 ml of methanol from the methanol extract was transferred to a new 4 ml glass vial with PTFE-lined lid. To this, we added 50 µl nicotine std (0.1 µg/µL) and then evaporated it to dryness with N_2_ gas. Once dry, the sample was reconstituted to 100µL for chemical analysis.

#### Alkaloid analysis

Gas Chromatography-Mass Spectrometry (GC-MS) was performed on a Shimadzu GCMS-QP2020 NX single quadrupole instrument. The injector was operated under split mode (20:1) at 250 °C and was in line with a 40 m x 0.25 mm i.d. SH-1-5MS 5% diphenyl/95% dimethyl polysiloxane column. Following previous methods (Saporito et al. 2010; Hovey et al. 2018; Jeckel et al. 2026b), we used a GC temperature program from 100 to 280 °C at a rate of 10°C per minute. Helium was the carrier gas with a flow rate of 1 ml/min. Fragmentation-based mass spectra were obtained using electron ionization mode at 70 eV, and scanning was performed for the range *m/z* 50-500. Chemical ionization mode was used to confirm molecular weight, and methane was used as the reagent gas. Following previously established methods (Saporito et al. 2010; Hovey et al. 2018; Jeckel et al. 2026b), quantification was based on triplicate electron impact runs and a comparison of average peak areas between the internal nicotine standard and decahydroquinoline.

## Results

Control frogs did not contain detectable amounts of DHQ. All experimental frogs in our DHQ-feeding group possessed DHQ, 4.2 ± 1.8 µg on average, but the exact quantity of the detected alkaloid varied (**Fig. 4b**; **Table S1**).

## Discussion

We designed, built, and validated a non-lethal, non-invasive Microcontroller-based Transcutaneous Amphibian Stimulator (miTAS). Despite its many advantages, the use of electrostimulation for collecting skin secretions from amphibians is currently limited by a lack of commercially available devices and the difficulty of in-house design and assembly of electronics by users without prior experience. The relative simplicity of our design aims to address this challenge, and our article provides detailed instructions for every step of the device assembly and programming. The device can be programmed to produce a variety of pulse shapes subject to the constraint that the maximum voltage cannot exceed 3.3V. This threshold value was sufficient in our experiment to stimulate secretion of skin alkaloid in the small frog *Ranitomeya imitator*.

The gas chromatography/mass spectrometry (GC/MS) analysis of DHQ content in control and alkaloid-fed frogs demonstrated that electrostimulation by miTAS device is a reliable, low-harm method to detect compounds present in the amphibian skin. The average amount of alkaloid detected in the frog’s skin in our experiment was 4.2 µg, representing only a small fraction (3.2%) of the total dose of 140 µg of DHQ each frog received. The accumulation of DHQ in poison frogs appears to be relatively low, and our DHQ recovery from the miTAS matches the 3% DHQ recovery from methanol extraction of whole skin in *Adelphobates galactonotus* (Jeckel at al., 2026b). Variability of DHQ concentrations in the experimental group is likely explained by differences in the size, sex, and age of frogs, combined with the diverse inherited abilities to sequester alkaloids, as was previously observed in field studies (Saporito et al., 2010, 2012; Savitzky et al., 2012).

Being cheap and easy to assemble, miTAS is restricted to the maximum voltage of 3.3V, which could be insufficient for secretion collection in larger subjects. That technical limitation arises from the use of a readily available microcontroller as a core part in our device. Future iterations of programmable electrostimulator will focus on redesigning the electronic circuitry with the goal to produce higher output voltage, expanding the device applicability to secretion collection in larger amphibians.

## Supporting information

Description of the Software Instalation for miTAS device

Description of the prototype device

Parts table

MassSpec data table S1

Software for miTAS in .txt format

Software for miTAS in .ino format

## Acknowledgements

SGL thanks Vas Lubchenko for help with logistics during the building phase and the writing. We thank Ashley Dye for the provided training in skin secretion collection, and multiple undergraduate students in the Stuckert lab for animal care in the frog colony. Large language model assistance was limited to Web search for finding additional citations. Work was funded by University of Houston startup funds to AMMS, NSF IOS-2319712 to AMMS and NSF GRFP grant No. 2136513 to GVA.

