## Supplementary material for "Microcontroller-based Transcutaneous Amphibian Stimulator (miTAS) for Collecting Skin Secretions from Small Amphibians": Description of the Software Instalation for miTAS device

**Installation and Setup of the Software for miTAS device**

1. Install the appropriate version of Arduino IDE app from the official website: <https://support.arduino.cc/hc/en-us/articles/360019833020-Download-and-install-Arduino-IDE>

2. The computer code used to program miTAS device is provided in the file ‘TAS.ino’; we also included the text of the program in the TAS.txt format (Supplemental Materials). On your terminal create a "TAS" subfolder and place the ‘TAS.ino’ file in that subfolder. Open the file with Arduino IDE. You should see the program’s text inside the app’s editor window. The “.ino” format is the internal Arduino’s format; it is not recognized by regular text editors. However, Arduino can also export the code in the text format, or one can copy the program from the Arduino’s editor window and paste it into a regular text editor.  Conversely, such text files can be copied and pasted directly into Arduino’s editor window. The same program in the text format is provided in the Supplementary Material, file name ‘TAS.txt’.

3. Open ‘File > Preferences’ on Windows/Linux (‘Arduino IDE > Settings’ on Mac) using the menu bar.

4. A pop-up window will open. In it, find ‘Additional boards manager URLs’ at the bottom. There is a textbox in the same line. Click the paste button to the right of the textbox. This will open a new window.

5. A popup will appear asking for addition URLs: paste in "<https://espressif.github.io/arduino-esp32/package_esp32_index.json>"

and click ‘OK’.

6. In the menu bar, select Tools > Board > Boards Manager.

7. In the textbox right under ‘BOARDS MANAGER’ in the upper left corner, type in "esp32 Dev Module". This initiates a search for the driver we need for this specific microcontroller. The search should produce an entry ‘esp32 by Espressif Systems’. Click ‘Install’ inside this entry. You will thus initiate that installation process; the process itself may take several minutes.

8. Finally we need to install an auxiliary set of files (a library) named “U8g2” for communication between the microcontroller and monochrome OLED screen. To do so, click the 3rd icon (a stylized image of books on a shelf) on the menu bar on the left side of the screen. Type ‘U8g2’ in the textbox under ‘LIBRARY MANAGER’. This should produce an entry ‘U8g2 by oliver’ at the top search result. Click ‘Install’ inside this entry.

The steps above complete the installation. The Arduino IDE app is now fully set up to manage this type of microcontroller. If the software developer or the library developer comes up with an update, you may be prompted to install it.

**Uploading the code to the microcontroller**

1. First, specify to the Arduino app which of the USB ports on the computer is connected to the microcontroller. To do so, click on the “Select Board” drop-down menu at the top of the app’s window. If ‘ESP32 Dev Module’ appears in the list, select it. If it does not, select the ‘Select other board and port’ entry at the bottom of the drop-down menu. A pop-up window will appear. In it, click “Show all ports”. You should see a list of all USB ports the computer has; their labels may not have obvious meanings. One of the entries may indicate that something is connected to it; if so, select it. In the worst-case scenario that no entry exhibits signs of connection, you might have to try each one until you find the correct one; click then on the top entry and go to the next Step.

2. Locate the “Upload” button at the top of the app’s window. The button is a circle containing a rightward arrow inside; hovering over it will reveal “upload”. Press the button. The upload will be attempted. If an error message containing “failed to connect” appears in the terminal at the bottom of the app’s window, this means the correct port was not selected. In this case, go back to Step 1 and select the second entry in the list of all ports and return to Step 2. Continue down the list of all ports, until you identify the correct one.

3. There is a possibility that the microcontroller is not in the boot mode during the upload. In this case, the error message containing “wrong boot mode detected” will appear in the terminal. If so, press down and hold the “boot” button on the controller while it is trying to connect; **Fig. 3a** in the main text. Once a connection is established, which will be indicated by messages in the terminal, you can let go of the “boot” button. In the permanent version of a device it’s important to have access to the “boot” button without the need to disassemble the device. For example, the USB port opening in the case can be made wide enough to allow one to access the “boot” button using a narrow flathead screwdriver or via a box design that allows you to quickly and easily open the box without affecting the interior parts.

Once the messages in the terminal indicate the upload has successfully completed, you should see readings on the device’s display. Click each of the device’s 4 buttons to see if they increase and decrease both the voltage and the duty cycle. A multimeter allows you to roughly test the voltage on the electrodes, but an accurate independent test would require an oscilloscope.

The microcontroller is now programmed and ready to use. The program is stored permanently on the microcontroller. The device automatically reboots when disconnected from a power source. If programming was done on prototype setup, we advise reassembling the components into a permanent device according to the instructions in the beginning of this Section; the breadboard setup can be used for testing the device but is not robust in terms of handling and does not provide secure connection suitable for long term use.

If necessary, the device can be reprogrammed by (a) connecting it to the computer using a proper USB cable, (b) starting up the Arduino app, (c) editing or creating the code within the Arduino app, and (d) uploading the modified code to the microcontroller using instructions above. As a simple example of such modification, the default duration of an individual pulse, t1, is set at 4 msec, but this can be readily changed in the code. We have included multiple comments in the code to facilitate editing.
