## Supplementary material for "Microcontroller-based Transcutaneous Amphibian Stimulator (miTAS) for Collecting Skin Secretions from Small Amphibians": Description of the prototype device

**Making a prototype device**

For the beginner users it is recommended to start with assembling a prototype device with the purchase of some additional supply. The microcontroller can be programmed already at this stage; alternatively it can be programmed and reprogrammed when part of a permanent device. One advantage of making a prototype first is that it allows one to test the components before investing the time and effort into making the finalized device with permanent connections.

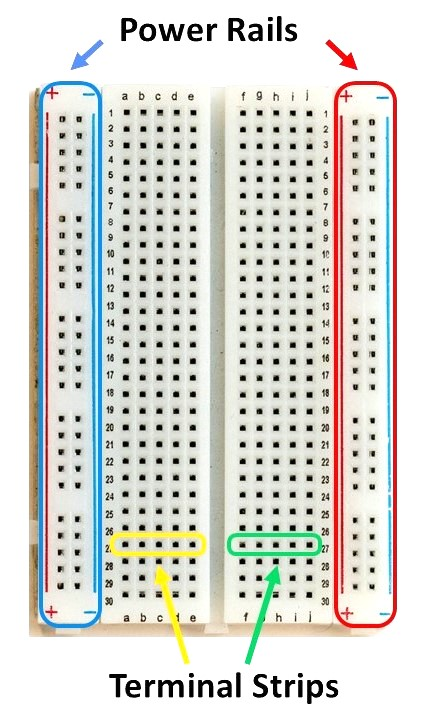

Figure S1. A top view of a breadboard. Only sockets comprising Terminal Strips are used to make the present device.

In the prototype device, we mount the components not on the protoboard, but on so-called breadboards. A breadboard, **Fig. S1**, is a plastic slab containing many sockets whose spacing matches the spacing between the pins on the microcontroller. The sockets are of two distinct varieties. In our assembly only the sockets viz, comprising the "Terminal Strips" were used. Each strip contains five sockets. The sockets within an individual terminal strip are electrically connected on the back of the breadboard. Distinct strips are *not* connected. We will not use the ‘Power Rails’. Breadboards are designed so that they can be joined along their long sides, via matching protrusions and recesses, thus allowing one to create large circuit boards. A set of two joined breadboards suffices to accommodate the ESP-32 controller. The connections shown in **Fig. 2** (Main text) can be realized by inserting wires in appropriate sockets. It is still desirable to use solder when connecting wires to the buttons to ensure good contact.
