## Supplementary material for "Microcontroller-based Transcutaneous Amphibian Stimulator (miTAS) for Collecting Skin Secretions from Small Amphibians": MassSpec data table S1

**Table S1. DHQ content in experimental and control frogs’ secretion (MassSpectrometry data)**

| **Frog ID** | **DHQ content by GS/MS; µg per sample** |
| --- | --- |
| Kimwipe tissue only | 0 |
| Control frog 1 | 0 |
| Control frog 2 | 0 |
| Control frog 3 | 0 |
| Control frog 4 | 0 |
| Control frog 5 | 0 |
| DHQ-fed frog 1 | 7.5 |
| DHQ-fed frog 2 | 4.2 |
| DHQ-fed frog 3 | 2.2 |
| DHQ-fed frog 4 | 3.6 |
| DHQ-fed frog 5 | 3.6 |
