## Supplementary material for "Microcontroller-based Transcutaneous Amphibian Stimulator (miTAS) for Collecting Skin Secretions from Small Amphibians": Software for miTAS in .txt format

// The code is written in C++. /* */ delineate multi-line comments. // precedes a one-line comment  

// Many microcontroller pins are labeled as D4, D18, D23 etc. In the code below these are labeled 4, 18, 23 etc. for brevity

// Initialize Display
#include <Arduino.h>
#include <U8g2lib.h>
#include <SPI.h>

// Constructor for Hardware SPI: U8G2_DRIVER_NAME_F_4W_HW_SPI(rotation, cs, dc, reset)
// Adjust the driver (SSD1306) and resolution (128X64) for your specific display [3, 11].
U8G2_SSD1306_128X64_NONAME_F_4W_HW_SPI u8g2(U8G2_R0, /* cs=*/ 5, /* dc=*/ 2, /* reset=*/ 4);

// the time is measured in milliseconds. The function that returns the runtime, "millis()", does so in milliseconds  
int pulseWidth=4;

// the following initializes the display and whether a pin is input or output
void setup() {
  //u8g2 is the name of the screen
  u8g2.begin();
  Serial.begin(9600);

  // these are the pins attached to the button, keep this in mind while attaching your buttons:
  // 14:increases voltage
  // 33: decreases voltage
  // 26:increases frequency
  // 12:decreases frequency
  // if you attach the wrong button to the wrong pin it is okay! You can change what each pin does further down into the loop() function.
  // The following initializes all the pins to take in input as well as utilizing pull-up resistors inside the microcontroller.
  // Keep in mind that the default value of buttons we use here, i.e. push-to-close buttons, with a pull up resistor is 1, and 0 when pushed.
  // If not using a pull up resistor, the logic would flip 1->0, 0->1.
  pinMode(12,INPUT_PULLUP);
  pinMode(14,INPUT_PULLUP);
  pinMode(26,INPUT_PULLUP);
  pinMode(33,INPUT_PULLUP);

  //this is the pin that outputs the voltage onto the frog
  pinMode(25, OUTPUT);

}
// hZ is the variable that defines the frequency (regular frequency, not circular frequency!). 
// Here we set the default value to 60 Hz
int hZ=60;
// Microcontroller's output voltage is adjustable on a scale from 0-255. 
// For instance, 0 corresponds to 0V, 127 is 1.65V, 255 to 3.3V. The relation is linear.
// the defualt value of voltage is arbitrarily chosen to be in the middle of the allowed range.
int volts=127;
//for the screen, it is wise to not update it too often as it is a demanding task and can cause issues
int lastTimeRendered=0;
void loop() {
  // timestamping the beginning of the current period of the wave
  int initTime=millis();
  //updates the screen, the number in the if statement is how often it renders, it's also how often it reads user input
  if(millis()-lastTimeRendered>100){

    /*
    the inverse logic of the buttons means that all the buttons will return a value of 1 when not being pressed on. 
    Imagine two opposing forces acting on an object. If you want the object to move up the downwards force 
    would have to weaken, which is why a minus sign is being used to increase a variable's value.
    The if statements below, that are prefixing the operations, ensure that we don't go out of range.
    */

    //increases the voltage, c.f. pin D14 on the diagram
    if(volts>0){volts-=digitalRead(14);};
    //decreases the voltage, c.f. pin D33 on the diagram
    if(volts<255){volts+=digitalRead(33);};
    //increases the frequency, c.f. pin D26 on the diagram
    if(hZ<1000/pulseWidth){hZ-=digitalRead(26);};
    //decreases the frequency, c.f. pin D12 on the diagram
    if(hZ>0){hZ+=digitalRead(12);};

    //built in screen functions that display the text
    u8g2.clearBuffer();					// Clear internal memory
    u8g2.setFont(u8g2_font_tiny5_tf );	// Choose a font
    u8g2.drawStr(10,10,"volts: ");	// Write something to the buffer
    u8g2.drawStr(10,25,"hZ: ");
    u8g2.drawStr(10,40,"pulseWidth: ");
    u8g2.drawStr(10,55,"dutyCycle: ");
    u8g2.setCursor(50,10);
    u8g2.print(3.3*(double)volts/255);

    u8g2.setCursor(50,25);
    u8g2.print(hZ);

    u8g2.setCursor(60,40);
    u8g2.print(pulseWidth);

    double dutyCycle=(double)100*pulseWidth*hZ/1000;
    u8g2.setCursor(60,55);
    u8g2.print(dutyCycle);

    u8g2.drawStr(70,10,"avgVolts");
    u8g2.setCursor(100,10);
    double avgVolt=(double)(3.3/255)*volts*(double)dutyCycle/100;
    u8g2.print(avgVolt);

    u8g2.sendBuffer();	// Transfer buffer to display
    lastTimeRendered=millis();				
  }
  //sets the voltage
  dacWrite(25,volts);
  //starts the on section of the square wave
  digitalWrite(25,HIGH); 
  while(millis()-initTime<pulseWidth){};
  //starts the off section of the square wave
  digitalWrite(25,LOW);
  // recall we measure time in milliseconds, hence time is 1000/frequency
  while(millis()-initTime<1000/hZ){};
}
